# Is once enough? Why seed collection timing matters for research and restoration

**DOI:** 10.64898/2026.12.21.775968

**Authors:** Franziska Merle Willems, Roman Dörr, Sascha Liepelt, Bendrik Baumeister, Lea Klepka, Lena Lerbs, Helene Villhauer, Anna Bucharova

## Abstract

- Seed collection provides the starting material for plant conservation, ecosystem restoration and ecological research, yet seeds are often collected within a single, short time window. Whether collection timing biases the genetic and phenotypic composition of the collected material is largely unknown.
- We collected seeds weekly over 10 months from a single population of *Stellaria media*, a predominantly self-fertilizing annual that sets seed nearly year-round. We grew the offspring in a common environment for two generations to separate maternal environmental effects from heritable differences among genotypes that reproduce at different times of the year.
- Collection timing affected all traits in both generations. Effects on seed weight, germination, biomass and capsule number were much weaker in the second generation, whereas effects on flowering time were not. Plants from winter- and spring-collected seeds included a group of late-flowering plants that was strongly heritable (72% of late lines flowered late again in the second generation, vs. < 1% of early lines) and almost absent among plants from summer- and autumn-collected seeds.
- Seed collection timing can therefore select non-randomly among genotypes. Single-visit collections may compromise the representativeness of seed bank accessions, the adaptive potential of restored populations and the validity of experimental comparisons.

## Introduction

Seeds are a fundamental resource for plant conservation, ecological research, and ecosystem restoration, serving both as repositories of genetic diversity and as starting material for population (re-)establishment (Etterson *et al*., 2016; Pedrini *et al*., 2020; Abeli *et al*., 2020). Seed collection is guided by best-practice recommendations, such as those developed by the Millennium Seed Bank at the Royal Botanic Gardens, Kew, which emphasize sampling across many maternal plants to capture genetic diversity while avoiding overharvesting (ENSCONET, 2009; Guerrant *et al*., 2014; Chapman *et al*., 2019). These guidelines also acknowledge that the timing of seed collection can bias the genetic composition of collected material, as sampling early or late in the season may disproportionately capture different genotypes (ENSCONET 2009). However, practical constraints often result in seed collection during a single, relatively short time window within a season, even though many species produce seeds over extended periods (Pedrini *et al*., 2020; Prive *et al*., 2021). This might lead to capturing only part of the variation present within a population. What this means for the traits of plants grown from these seeds is still largely unknown, and the present study addresses that question.

Collection timing may affect offspring traits through two non-exclusive pathways: maternal effects and non-random genotype sampling. Maternal effects arise because seeds that ripen at different times of the season may experience different environmental conditions during development, both through the mother plant and through the local environment acting directly on the developing seeds (Penfield & MacGregor, 2017; Bezodis & Penfield, 2024a). Such seasonal variation in temperature, light, and resource availability during seed maturation can influence seed provisioning and hormonal signaling, resulting in differences in seed mass and other seed characteristics that influence seed dormancy, germination, plant growth and phenology (Galloway, 2005; Donohue, 2009; Bezodis & Penfield, 2024a). As a result, seeds collected at different times can differ in a number of traits even when produced by the same maternal plant, reflecting plastic responses during seed development (Vu *et al*., 2015; Valentin *et al*., 2023). Such maternal effects can strongly influence early growth and establishment of plants grown from wild collected seeds and mostly disappear in subsequent generations (Herman & Sultan, 2011a; Van Dooren *et al*., 2020; Bezodis & Penfield, 2024a).

In addition to maternal effects, differences among offspring may also arise from genetic differences, if different genotypes flower and reproduce at different times of the year. Because flowering time is often heritable and strongly correlated with the time of seed ripening, collecting seeds at a single time point may capture only a subset of genotypes, leading to unintended selection (Franks *et al*., 2007; Burgess *et al*., 2007; Ågren *et al*., 2017; Nashoba & Kono, 2020). Thus, collecting seeds at only a single time point can cause selection for genotypes that have ripe seeds at that moment. Moreover, flowering time can be (genetically) correlated with other life-history traits such as seed dormancy, germination timing, growth rate, plant size, seed production, and allocation to vegetative vs. reproductive structures (O’Neil, 1997; Debieu *et al*., 2013; Austen *et al*., 2017; Taylor *et al*., 2017; Rubin *et al*., 2019; Maple *et al*., 2024). Selection imposed by seed collection timing may therefore also indirectly shift these correlated traits.

For unintended selection to occur, there must be genetic variation in phenological traits within the source population. Such variation has been documented for model species such as *Arabidopsis thaliana* (Le Corre, 2005; Méndez-Vigo *et al*., 2013, 2022; DeLeo *et al*., 2026). For non-model species, especially widespread weeds and ruderal plants, empirical data on within-population phenological variation and its genetic basis are scarce, with only a few recent examples from herbaceous and woody species (Iler et al. 2023; Adhikari et al. 2021; Reed et al. 2022). Common-garden and quantitative-genetic studies using replicated families or controlled crosses have found significant within-population genetic or family-level variation in flowering phenology in several non-model plants (Salmela et al. 2013; Poyatos et al. 2023; Iler et al. 2023). This suggests that unintended selection through seed collection timing is likely in many species.

Selection caused by seed collection timing can conflict with the goals of conservation, restoration, and basic research. In conservation and restoration, seed collection aims to preserve the natural range of genetic and phenotypic variation (Kettenring *et al*., 2014; Espeland *et al*., 2017), because genetic diversity is essential for evolutionary responses to environmental change and for long-term population persistence (Booy *et al*., 2000; Barrett & Schluter, 2008; Chung *et al*., 2023). In basic research, differences in seed collection timing may also bias results if they influence the traits of plants grown from collected seeds. Despite these concerns, the ecological and evolutionary consequences of seed collection timing have rarely been tested experimentally.

To address this gap, we repeatedly collected seeds from a confined population of *Stellaria media* (L.) Vill. and conducted a common garden experiment over two generations to test how seed collection time affects the traits of plants grown from these seeds. *Stellaria media* is a predominantly self-fertilizing annual that flowers and produces seeds throughout the year, which allowed us to collect seeds weekly over a 10-month period. While such a long seed-producing period is rather exceptional, it is well suited to demonstrate the possible effects of seed collection timing on plant traits. If differences among collection times are genetically based, they should be repeatable across generations grown under common conditions, whereas purely maternal environmental effects are expected to weaken (Bischoff & Müller-Schärer, 2010; Franks *et al*., 2017). We tested two hypotheses: (1) The time of seed collection affects offspring traits, including germination, phenology, and biomass. These effects can be caused by maternal effects and/or be due to genetic differences among genotypes that reproduce at different times of the year. (2) Effects of collection timing are weaker in the second generation grown under controlled conditions, because many maternal effects are expected to diminish across generations, whereas genetic differences should persist.

## Materials and Methods

### Study species

*Stellaria media* (L.) Vill. (Caryophyllaceae) is a widespread, frost-hardy annual or winter annual herb that can germinate, flower, and set seed throughout much of the year (Sobey, 1981; Defelice, 2004; Lepší *et al*., 2019). The species is predominantly self-pollinating (Defelice, 2004). Because the *S. media* complex includes closely related taxa and cytotypes that may differ in ploidy, we checked our plants for diagnostic morphological characters following Lepší et al. (2019). We found no morphological indication that more than one taxon was present in our experiment.

### Seed collection in the field

We collected seeds weekly from 30 April 2023 to 25 February 2024 on an area of 450 m × 650 m in an agricultural landscape near Homberg/Ohm, central Hesse, Germany (50°43’50.6”N 8°59’09.2”E). The habitat of the species in the area includes road verges, agricultural fields and disturbed grasslands. On each collection date, we walked the same route and collected visibly mature seeds from 5–25 maternal plants spaced at least 100 m apart. In total, we collected seeds from 494 maternal plants. On seven dates (10 September–1 October 2023 and 21 January–4 February 2024), we found no plants with mature seeds. As we did not mark the plants from which we collected seeds, it is possible that we collected seeds from one plant at multiple subsequent dates, although this was likely not frequent. Nevertheless, we refer to each collection date and plant as “maternal plant” for the purpose of this study, and we assigned it a unique identification number. We air-dried seeds at room temperature, counted and weighed them, calculated mean seed mass per maternal plant, and stored them in paper bags at room temperature until sowing.

### Greenhouse experiment – first generation (G1)

On 6 March 2024, we sowed 10 seeds per maternal plant (total: 4,940 seeds) into 0.5-L pots filled with commercial potting soil (Hawita® Fruhstorfer Erde, type LD 80), one pot per maternal plant. We arranged pots in a fully randomized design in a greenhouse at the University of Marburg, Germany. Plants were grown under natural light only, watered regularly, and not fertilized. We set the greenhouse temperature to 15 °C to promote germination (Grundy *et al*., 2000). However, temperature was higher on sunny days. We defined germination as cotyledon emergence and checked pots every two days. Of the 494 pots, 475 produced *S. media* seedlings; in the remaining 19 pots no seedlings emerged, and these were included in the germination analysis with zero germination. Nineteen days after sowing, we calculated the proportion of seeds that germinated in each pot. Subsequently, we retained only one random seedling per pot and removed all others. All subsequent measures were taken on the focal plant growing from the remaining seedling. We watered the plants as needed.

We recorded time to flowering as days from sowing to the first appearance of visible white petals, time to seed set as days from sowing to the first ripe seed capsule. For each plant, for two weeks after the first ripe capsule, we collected and counted ripe seed capsules. We then terminated the plant, counted any remaining immature capsules and harvested its aboveground biomass. We terminated the experiment after 105 days from sowing, on 19 June 2024, and harvested aboveground biomass from all remaining plants, (n = 42): eight had not flowered, nine had flowered but not produced ripe seeds, and 25 had produced their first ripe capsule less than two weeks before the end of the experiment, so their capsules were collected over a shorter period. We dried aboveground biomass at 60 °C for 24 h and weighed it to obtain total aboveground dry mass. We air-dried collected seeds at room temperature, counted and weighed them, and calculated mean seed mass per plant. The seeds were subsequently stored in a fridge at 8 °C.

### Greenhouse experiment – second generation (G2)

We used the seeds produced by the plants of the first greenhouse generation to establish a second greenhouse generation on 28 February 2025. We sowed 10 seeds from each of 457 first-generation plants, or all available seeds for five plants that had produced fewer than 10. No seedlings emerged in nine pots, leaving 448 plants. We grew the plants in the same way as the first generation and ended regular monitoring after 117 days, on 25 June 2025. By then, 440 plants had flowered and 432 had produced ripe seeds; plants that had not flowered or set seed were treated as right-censored. Afterwards, some plants were repotted and moved to a net house to propagate the lines; observations made there were not used in the analyses, and no biomass or capsule data were recorded for these plants (n = 12). A further 11 plants wilted before harvest. We measured the same traits as in the first generation, with one exception: because unripe seed capsules were sometimes difficult to distinguish from closed flowers or large buds, we counted all reproductive structures that could potentially develop into seed capsules, including buds and flowers.

### Statistical analyses

#### Data processing and censoring

Some individuals had not flowered or produced ripe seed capsules by the end of the observation period. These observations were not excluded because they still contain information: the event time was known to be later than the final observation day. Excluding them would have introduced a bias because these late individuals were not evenly distributed across collection months. We therefore analysed time to flowering as a time-to-event trait with right-censoring, which means that the event had not occurred by the end of observation, but may have occurred later. We recorded the time from sowing to flowering or to the first ripe seed capsule and an event indicator (1 = event observed, 0 = event not observed). For individuals without an observed event, the recorded time was the final observation day, and the outcome was treated as right-censored (see below).

#### Models investigating the effect of seed collection time

All analyses were performed in R (v. 4.4.2; (R Core Team, 2024) using Bayesian generalized additive models fitted with the R package brms (v. 2.23.0; Bürkner 2018, 2017). The package brms provides an interface to the Stan software for fitting Bayesian regression models (Carpenter *et al*., 2017). Models were run using CmdStanR (v. 0.9.0), the R interface to CmdStan (v. 2.38.0), the command-line interface to Stan (Stan Development Team, 2022; Gabry *et al*., 2025). Right-censoring was implemented with the brms package using the cens() function. Prior distributions were specified to reflect weakly informative, biologically plausible assumptions. For exact prior specifications see Supporting Information Table S1. Models were fit with 4 chains and 2000 iterations per chain (1000 warmup). Sampling settings used max_treedepth = 15 and adapt_delta of 0.95–0.999 as needed. Convergence and sampling quality were assessed using standard diagnostics (R-hat, effective sample size, divergent transitions). Full model formulas are provided in Methods S1, and model diagnostics in Notes S1.

We focused on the following traits as response variables: seed weight, germination success, time to flowering, aboveground biomass and seed capsule number. We used response distributions appropriate to each data type: seed weight and biomass were modelled with a Gaussian distribution, germination success with a beta-binomial distribution, time to flowering with a right-censored Weibull accelerated failure time (AFT) model, and seed capsule counts with a negative binomial distribution. To test whether the timing of wild seed collection affected traits of plants grown from these seeds, we modelled each trait as a response variable with collection week (1–52) as the main explanatory variable. To capture how traits changed continuously across the year, collection week was included as a cyclic smooth term using a cyclic cubic spline (basis dimension k = 10). A spline is a flexible curve fitted through the data that can capture non-linear patterns without assuming a fixed functional form; the cyclic version ensures a smooth transition between week 52 and week 1, reflecting the continuous, year-round nature of seed collection. Our main models estimate the total effect of collection timing on each trait and therefore contain no covariates. Because seed weight and biomass are themselves affected by collection timing, we fitted additional models that included the weight of the sown seeds (germination), the weight of the maternal seeds (seed weight in the second generation) or aboveground biomass (seed capsule number) as covariates. These models test whether seasonal effects persist at a given seed weight or plant size.

During model development, exploratory plots indicated that variation in traits differed strongly across collection weeks: some collection periods produced similar trait values among individuals, whereas others produced highly variable trait values. Models assuming constant variability across the year thus did not adequately capture this pattern. We therefore used models in which variability was allowed to change smoothly with collection week, because they predicted new data much better than models without seasonally varying variability based on PSIS-LOO model comparison (Vehtari et al. 2017; R package loo v. 2.8.0; ΔELPD between 13.5 and 87.3 in the first generation, Table S2). PSIS-LOO is an approximate leave-one-out cross-validation method that compares models by repeatedly leaving out one observation at a time and estimating how well the model predicts the omitted data. Seasonally varying variability was implemented by modelling the relevant dispersion parameter as a cyclic smooth of collection week. Depending on the response distribution, the dispersion parameter was the residual standard deviation (σ) for Gaussian models, beta-binomial precision (φ), Weibull shape, or negative-binomial shape. The spline basis dimension for these dispersion models was set to *k* = 6, providing enough flexibility to capture seasonal changes in variability without overfitting. To test whether seed collection timing affected a trait, we compared each model with the same model without the seasonal smooth on the mean (dispersion smooth and covariates kept) using PSIS-LOO, and considered an effect supported when the difference in expected log predictive density (ΔELPD) exceeded 4 and twice its standard error. In simple terms, ELPD measures how well a model predicts plants that were left out when fitting it; a positive ΔELPD means that the model with a seasonal effect predicts these plants better than a model assuming that collection timing has no effect, and the larger ΔELPD is relative to its standard error, the clearer the improvement. In the text, we report the highest and lowest values of the predicted mean curve (posterior median). As effect size, Table S2 gives the amplitude, calculated as the difference between the highest and lowest predicted mean across the weeks in which seeds were collected for each posterior draw (median and 95% credible interval, CrI); because it accounts for uncertainty in the shape of the curve, it is slightly larger than the difference between the reported extremes. A more flexible seasonal smooth (k = 15) did not improve the models (Notes S2).

#### Late-flowering plants and sensitivity analyses

A minority of plants flowered much later than the rest or not at all (Notes S1). A single Weibull distribution cannot capture this. We therefore also modelled the probability of late flowering with a Bernoulli model with the same cyclic smooth. We defined late flowering as no flowering by day 70, the start of a gap in flowering times in both generations (Notes S1, Fig S1); results were similar with a cut-off of day 80. Plants censored before day 70 were excluded. We tested heritability of late flowering with Fisher’s exact test on the early/late classification of lines across both generations.

We ran two sensitivity analyses (Notes S2). First, because plants were harvested two weeks after their first ripe capsule, later-flowering plants grew longer, so we tested whether this explained the seasonal effect on biomass. Second, we tested whether capsule numbers were biased by 25 first-generation plants whose capsule collection was cut short at the end of the experiment.

#### Correlation analyses

To understand consistency of trait values across generations, we calculated Pearson correlation coefficients between the trait values as expressed by the offspring of a given maternal plant in generation 1 and in generation 2. Such correlations can arise simply because both generations of a line share the same collection week, which itself affects the traits. To test whether lines also differ consistently from other lines collected at the same time, we additionally correlated the residuals of each line between generations, i.e. the observed value minus the value predicted by the main model for its collection week. This removes the shared seasonal pattern. All correlations used the lines or plants with values for both traits; flowering and seed-ripening times of plants that had not flowered or set seed by the end of the experiment were excluded, because their true values are unknown. To understand relationships among traits within generations, we calculated pairwise correlations between traits as expressed by the same plant and corrected for multiple testing using the Benjamini-Hochberg procedure. These analyses were intended to describe patterns of association among traits and across generations, rather than to infer causality.

## Results

### Effects of seed collection timing

Seed collection timing affected all traits in both generations (Fig. 1; Table S2). Values are predicted means from the models (highest vs. lowest across collection weeks); observed values varied even more widely (Fig. 1).

**Fig. 1:**
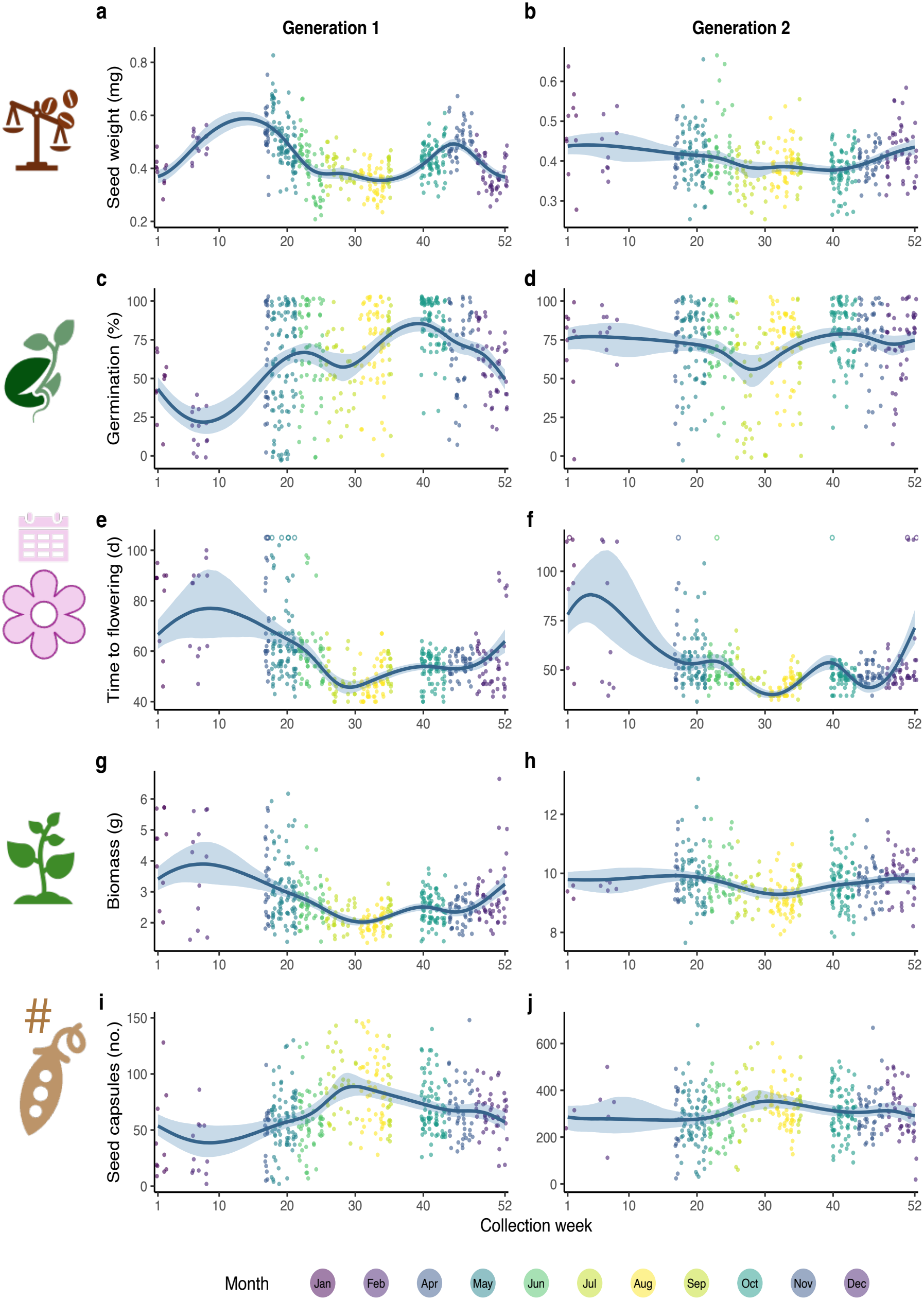
Seasonal effects of seed collection timing on traits of *Stellaria media* (seed weight, germination rate, time to flowering, aboveground biomass and number of seed capsules) across two consecutive generations. Points show individual observations colored by month of seed collection. Lines and shaded areas show the posterior median and 95% credible interval of the mean predicted by the main models (cyclic splines of collection week, without covariates). Seed collection timing affected all traits in both generations (PSIS-LOO comparison with models without the seasonal smooth; Supporting Information Table S2). Collection week was modelled cyclically to account for continuity across the annual cycle. In generation 1, seed weight refers to the field-collected seeds; in generation 2, to the seeds produced by generation-1 plants. In generation 2, capsule number includes all reproductive structures (buds, flowers and capsules). Open circles: plants that had not flowered by the end of the experiment, shown at their censoring day. No seeds were collected in weeks 3–5, 9–16 and 36–39, so the curves are interpolated there. Germination values are jittered vertically for visibility; the y-axis of panel (j) is truncated at 700 (two plants with > 900 capsules not shown).

In the first generation, differences were large for all traits. Field-collected seeds were heaviest in late April and lightest in late August (0.56 vs. 0.35 mg). Germination was highest for seeds collected in early October and lowest for those collected in late February (85% vs. 22%). Plants from seeds collected in late July and early August flowered earliest, produced the most capsules and accumulated the least biomass, whereas plants from late-February-collected seeds flowered latest, produced the fewest capsules and were largest (time to flowering 46 vs. 77 days; capsules 89 vs. 39; biomass 2.0 vs. 3.9 g).

In the second generation, differences were considerably smaller for seed weight (0.44 vs. 0.38 mg), germination (79% vs. 56%, lowest for lines collected in mid-July) and biomass (9.9 vs. 9.3 g). The number of reproductive structures ranged from 273 to 353. The difference in time to flowering was at least as large as in the first generation (38 vs. 86 days for lines collected in early August vs. early February). Trait variability also changed with collection timing: models with seasonally varying dispersion predicted the data better than models with constant dispersion for all traits (Table S2).

### Late-flowering plants

Time to flowering was strongly right-skewed in both generations: most plants flowered after c. 40–65 days, whereas 11% (first generation) and 6% (second generation) had not flowered by day 70. These late plants came almost exclusively from seeds collected in winter and spring, where they formed a second group (26% of plants from winter- and from spring-collected seeds in the first generation; 21% and 10% in the second), and were nearly absent among plants from summer- and autumn-collected seeds (≤ 3%; Notes S1). Accordingly, the predicted probability of late flowering depended strongly on collection timing in both generations (Table S2): it was close to zero for seeds collected in late summer and autumn and highest for seeds collected in February (c. 70% in the first and c. 60% in the second generation). The late-flowering type was passed on to the next generation: 72% (23 of 32) of lines that flowered late in the first generation flowered late again in the second, compared with only 0.7% (3 of 414) of lines that flowered early (Fisher’s exact test, odds ratio = 322, 95% CI 80–2075, P < 0.001), indicating that it is strongly heritable.

### Seed weight, biomass and growth duration

Including seed weight as a covariate did not reduce the seasonal effects on germination or on seed weight in the next generation (amplitudes changed by less than 10%), although heavier seeds germinated better in the first generation (Table S2). The seasonal effect on biomass, in contrast, was largely tied to flowering time: later-flowering plants were harvested later and were larger, and accounting for growth duration reduced the seasonal amplitude of biomass by 70–80% in both generations (Notes S2). Including biomass reduced the seasonal effect on capsule number by c. 13% in the first generation and increased it in the second, because plants from summer-collected seeds produced more capsules despite lower biomass. Accounting for the 25 first-generation plants whose capsule collection was cut short reduced the seasonal amplitude in capsule number by c. 27% but did not change its pattern (Notes S2).

### Correlations across generations and among traits

Lines that flowered early or late, ripened early or late, or had high biomass in the first generation tended to do so again in the second (r = 0.79, 0.70 and 0.38; Fig. 2). Correlations were weaker for capsule number and germination (both r ≈ 0.20) and absent for seed weight (r = 0.07) (Fig. 2). After removing the shared seasonal pattern, time to flowering was still clearly correlated between generations (r = 0.66), i.e. lines also differed consistently from other lines collected at the same time; for biomass and capsule number these correlations were weak (0.29 and 0.13) (Table S3).

**Fig. 2:**
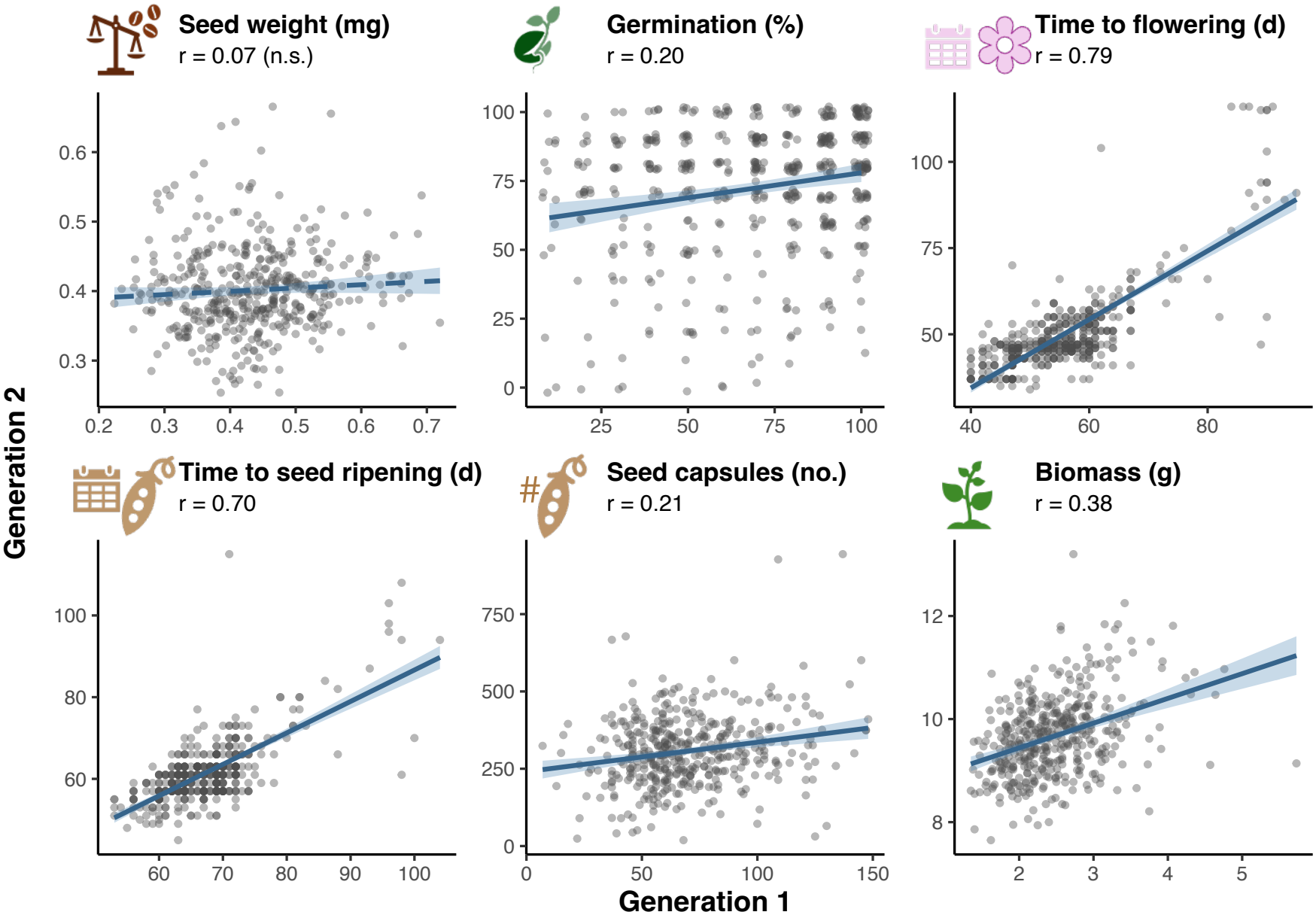
Relationships between the traits of the offspring of a given maternal plant in generation 1 and in generation 2 of *Stellaria media*. Each point represents one maternal line. Trait values in the first generation were positively correlated with trait values in the second generation in all traits except seed weight. Lines show linear regressions with 95% confidence bands; the dashed line marks the only non-significant correlation (seed weight). Pearson r is given in each panel (95% CI and n: seed weight 0.07, −0.02 to 0.16, n = 454; germination 0.20, 0.11–0.29, n = 457; time to flowering 0.79, 0.75–0.82, n = 440; time to seed ripening 0.70, 0.65–0.74, n = 432; seed capsules 0.21, 0.12–0.30, n = 425; biomass 0.38, 0.29–0.45, n = 425). Seed weight: field-collected seeds (generation 1) vs. seeds produced by generation-1 plants (generation 2). Time to flowering and to seed ripening include only lines that flowered or set seed in both generations. Germination values are slightly jittered for visibility.

All trait correlations are shown in Fig. 3. Within generations, time to flowering and time to seed ripening were almost interchangeable (r = 0.95). Later-flowering plants had more biomass (r = 0.78 and 0.44 in the first and second generation) but fewer capsules or reproductive structures (r = −0.53 and −0.42). Capsule number and biomass were negatively correlated in the first generation (r = −0.32). This largely reflects the harvest protocol: early-flowering plants were harvested earlier and therefore had less time to accumulate biomass, whereas capsule counts of some late-flowering plants were cut short by the end of the experiment (Notes S2). In the second generation, where all reproductive structures were counted and no counts were cut short, plants with more biomass produced more reproductive structures (r = 0.30). Seed weight and germination were only weakly related to later traits (|r| ≤ 0.30).

**Fig. 3:**
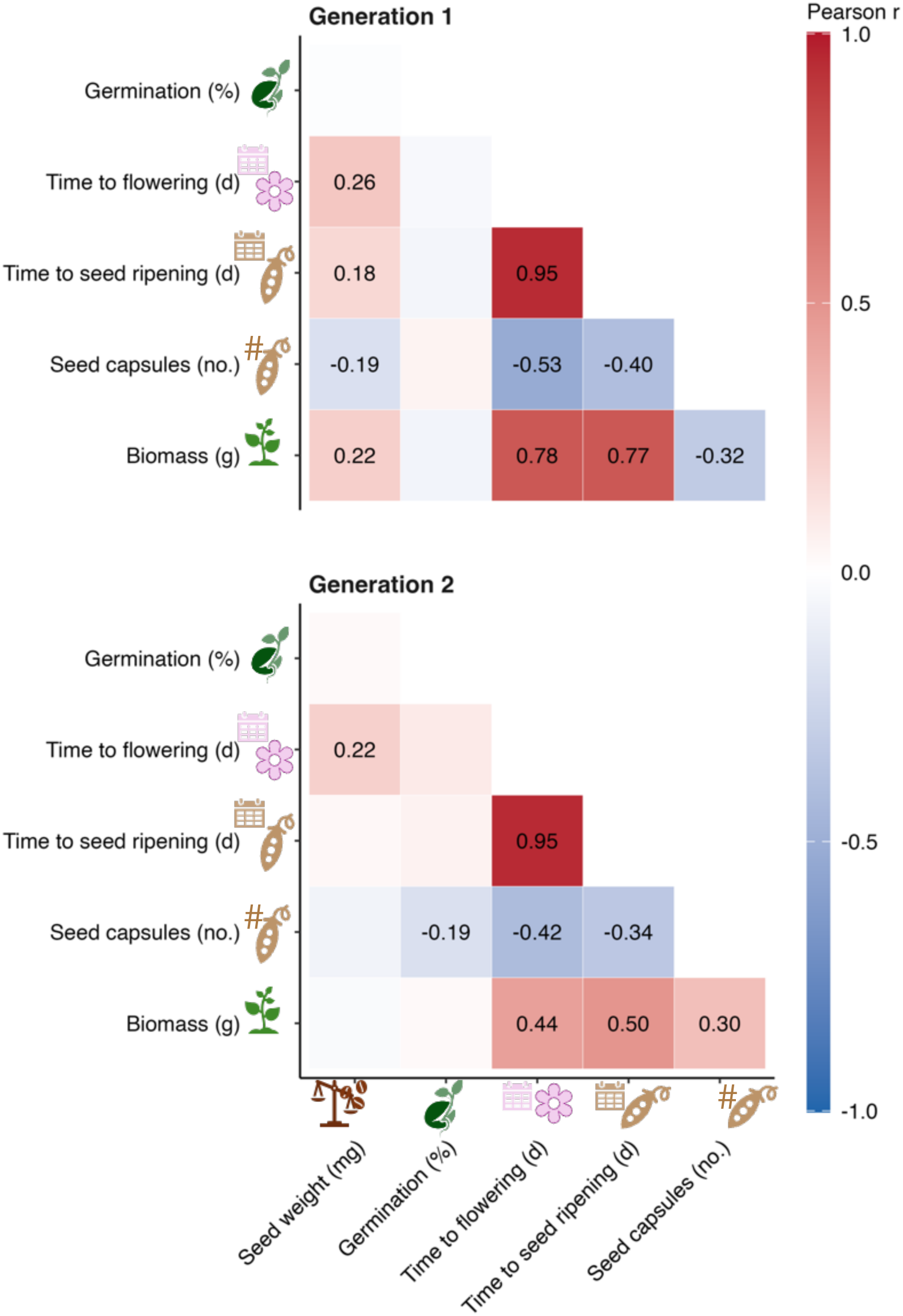
Correlations among traits in generation 1 (top) and generation 2 (bottom) of *Stellaria media*. Heatmap showing pairwise Pearson correlation coefficients among seed, germination, phenological, growth and reproductive traits measured in the first and second generation. The seed weight in the first generation corresponds to the weight of the seeds collected in the wild, whilst in the second generation it refers to the weight of the seeds produced by the first generation and subsequently used to produce the second generation. Colors indicate the strength and direction of correlations, with warmer colors representing positive correlations and cooler colors representing negative correlations. Values in each cell give the correlation coefficient. Each coefficient is based on all plants with values for both traits; censored flowering and seed-ripening times were excluded. Only coefficients significant after false discovery rate correction (Benjamini–Hochberg, within each generation; q < 0.05) are shown.

## Discussion

Seed collection from wild populations is most commonly done during a single visit or within a narrow time window, often constrained by logistical and financial resources (ENSCONET, 2009; Pedrini *et al*., 2020). Here we show that this practice can have measurable consequences for the traits of plants grown from those seeds. In a common garden experiment spanning two greenhouse generations, plants raised from seeds collected at different times across the year differed in germination rate, flowering phenology, biomass, and reproductive output. These patterns were partly heritable and thus at least partly driven by genetic differences among plants reproducing at different times of the year. Consequently, a single collection visit would sample only part of the genotypes present in the population. Our findings are relevant for seed banking, ecological restoration, and experimental research, all of which require representative sampling of natural variation.

### Seed weight and germination rate

Seed collection timing strongly affected the traits of the wild-collected seeds. Seed weight was highest in late April and lowest in late August. Germination followed a different seasonal pattern, peaking for seeds collected in early October and reaching its lowest point for those collected in February. These differences were much smaller in the second generation, grown under common conditions, suggesting that they arose mainly from environmental conditions during seed development, such as temperature, day length and resource availability. Such conditions can alter the physiology and resource allocation of the mother plant, which in turn affects how seeds are provisioned and which hormonal or chemical signals they receive during development (Galloway & Burgess, 2009; Bezodis & Penfield, 2024b). Our results are consistent with findings in other plants, where seeds maturing under stressful or resource-limited conditions tend to be less well provisioned and less viable or more dormant (Fenner & Thompson 2005; Herman & Sultan 2011). The lower seed weight of seeds collected in late summer likely reflects heat or drought stress experienced by mother plants during seed maturation, whereas the reduced germination of seeds collected from late autumn onward may reflect increased primary dormancy induced by low seed-maturation temperatures. Such temperature-induced dormancy is a well-documented response that prevents germination under unfavorable conditions (Fenner & Thompson, 2005; Kendall & Penfield, 2012). Alternatively, or additionally, the low germination of winter-collected seeds may reflect incomplete after-ripening: because all field-collected seeds were sown on the same date, seeds collected in winter had been stored for only a few weeks, whereas seeds collected in spring and summer had been stored for up to 10 months. The disappearance of the winter germination minimum in the second generation, in which all seeds had been stored for a similar period, is consistent with this explanation. Both explanations point to dormancy rather than seed provisioning: although heavier seeds germinated better, seed weight did not explain the seasonal pattern in germination. The differences in seed traits are unlikely to result from genetic differentiation, because they were substantially reduced in the second greenhouse generation.

### Adult traits

In the first generation, plants from summer-collected seeds flowered earlier, produced more capsules and accumulated less biomass than plants from seeds collected in winter. In line with our second hypothesis, the differences in seed weight, germination, biomass and capsule number were much smaller in the second generation, suggesting that they largely reflect maternal environmental effects. Time to flowering, in contrast, varied at least as strongly in the second generation and was the trait most strongly correlated between generations, indicating heritable differences.

The seasonal effect on time to flowering consisted mainly of a heritable group of late-flowering plants that was common among plants from winter- and spring-collected seeds and almost absent among plants from summer- and autumn-collected seeds. Lines also differed consistently in time to flowering within collection dates (r = 0.66 between generations, after removing the seasonal pattern; Table S3), indicating heritable variation not only among but also within collection dates. This is consistent with flowering time being a highly heritable trait (Villhauer *et al*., 2026), and with quantitative genetic studies in other plants reporting genetic variance in flowering phenology within populations (Salmela *et al*., 2013; Rubin *et al*., 2019; Reed *et al*., 2022; Iler *et al*., 2023; Poyatos *et al*., 2023). Earlier flowering of plants from summer collected seeds could be a drought escape strategy: an earlier onset of flowering has been shown to evolve very rapidly in annual plants facing summer droughts (Franks *et al*., 2007). Later-flowering plants were larger, consistent with the trade-off between early reproduction and larger size at reproduction in annual plants: later-flowering individuals grow for longer, which can allow them to produce more seeds when the growing season is long enough (Obeso, 2002; Kazan & Lyons, 2016; Wingler & Soualiou, 2025). However, in our experiment, growth duration explained most of this difference: accounting for it removed c. 80% (first generation) and 70% (second generation) of the seasonal effect on biomass (Notes S2). Plants from summer collected seeds thus completed their life cycle faster rather than growing less per day.

Plants from summer-collected seeds combined low biomass with high capsule numbers, contrary to what a simple resource-limitation view would predict. Part of this pattern is methodological: capsule collection of 25 late first-generation plants was cut short by the end of the experiment, which accounted for c. 27% of the seasonal difference in capsule number and for the negative relationship between capsule number and biomass among plants collected at the same time (Notes S2). In addition, some of the latest-flowering plants started to reproduce when the greenhouse became hot in the second half of May, which probably reduced their reproductive output. Early-flowering plants may also have allocated a larger proportion of their resources to reproduction, consistent with a fast, reproduction-first strategy (Bazzaz et al., 2005), but our data cannot distinguish this from the experimental effects above.

Our estimates are likely conservative rather than inflated. In the second generation, plants that had not finished reproducing by the end of monitoring (n = 12) or wilted before harvest (n = 11) lack biomass and capsule data, and most came from winter-collected seeds. Lines that flowered late and had not set seed in the first generation could not be sown in the second. Both remove late plants, so seasonal effects and the share of late-flowering plants in the second generation are probably underestimated.

### Extrapolation to other species

*Stellaria media* is an unusual study species because it can flower and produce seeds throughout much of the year. The effects we observed might therefore be stronger than in species with a more constrained reproductive season. Nevertheless, collection timing effects are probably not unique to year-round seeding plants. Even in our data, variability shifted strongly over short time windows. Plants from winter- and spring-collected seeds included a group of late-flowering plants (10–26% in both generations), which was almost absent among plants from summer- and autumn-collected seeds (≤ 3%). Thus, even a shift of a few weeks in collection timing can substantially alter which part of a population’s phenological diversity is captured.

Many wild species harbor heritable variation in flowering time within a single population (Salmela *et al*., 2013; Reed *et al*., 2022; Iler *et al*., 2023a; Poyatos *et al*., 2023). This indicates that the conditions for unintended selection through collection timing are likely met in many species. Accordingly, it has been shown that early and late seed harvests of two perennial grasses grown in a common garden for seed propagation for ecosystem restoration indeed select for early and late maturing genotypes (Dyer *et al*., 2016) and that single-pass harvests at peak seed production could exclude up to 10–27% of individuals within a seed lot (Privé *et al*., 2021). Similarly, farm propagation of wild-collected seeds reduces within-population variation in flowering time and produces more synchronized flowering within just a few cultivated generations, probably through single-pass harvests (Conrady *et al*., 2023). This indicates that unintended selection through seed collection can erode phenological diversity and diversity in associated traits, although the magnitude of collection timing effects will likely be smaller in species with shorter flowering windows than in *S. media.* Taken together, our results and previous findings suggest that the timing of seed collection deserves more attention as a potential source of unintended selection.

### Consequences for seed banking, restoration, and experimental research

Seeds serve as repositories of genetic diversity and as starting material for population re-establishment, and the value of wild-collected seed material in conservation, restoration, and research depends on how well it represents the source population (ENSCONET, 2009; Kettenring *et al*., 2014; Guerrant *et al*., 2014). The findings described in this study suggest that this representativeness cannot be taken for granted when collection is restricted to a single time point because such collection may capture only part of the heritable phenotypic variation present in the population. For seed banks, single-visit collection may produce unrepresentative samples that miss early- or late-reproducing plants, undermining the goal of preserving a population’s full genetic and phenotypic diversity. In ecological restoration, the resulting reduction of heritable variation may limit the adaptive potential of restored populations and possibly impact community establishment and resilience (Espeland *et al*., 2017; Leger *et al*., 2024). For experimental research, differences observed between populations or treatments in common-garden studies may partly reflect when seeds were collected rather than true biological differences, potentially confounding conclusions about population divergence, local adaptation, or treatment effects.

### Practical recommendations for reducing timing biases

Our findings raise the question of how timing biases in seed collection can be avoided or minimized. The ideal solution would be to collect seeds across the full reproductive season, ensuring that early-, mid-, and late-reproducing plants are all represented. Where resources do not allow this, even a single additional collection — one early or late in the season — would be a meaningful improvement. Because lines also differed heritably in flowering time within collection dates, the number of plants sampled per visit matters as well: collecting from many plants at each visit captures more of this within-date variation. For species with a late-flowering type like the one we found, collections should also include plants that reproduce late in the season.

## Acknowledgements

…

## Author contributions

AB conceived the idea; AB with RD, SL and FMW planned and designed the research; RD collected the seeds and performed the experiment with the first generation; FMW, SL, BB, LK and LL performed the experiment with the second generation; FMW analysed the data; FMW wrote the manuscript with input from all authors.

## Data availability

The data and R code that support the findings of this study will be made openly available in [repository Zenodo] at [DOI].

## Supporting Information

Fig. S1 Flowering times of all plants in both generations, coloured by season of seed collection.

Fig. S2 Posterior predictive checks of the main models (distribution of observed and simulated data).

Fig. S3 Posterior predictive checks of trait variability (standard deviation of observed and simulated data).

Fig. S4 Average prediction error of the main models against collection week.

Fig. S5 Posterior predictive checks of time to flowering by season of seed collection. Fig. S6 Posterior predictive checks of the late-flowering models.

Fig. S7 Posterior predictive checks of the models with covariates.

Methods S1 Model formulas of all Bayesian models.

Notes S1 Model diagnostics.

Notes S2 Sensitivity analyses.

Table S1 Prior distributions used in the Bayesian models.

Table S2 Summary of models evaluating effects of seed collection timing on offspring traits.

Table S3 Correlations of trait values of the same lines between generations, before and after removing the shared seasonal pattern.

Table S4 Convergence diagnostics of the Bayesian models.

