## Supplemental Material for "Is once enough? Why seed collection timing matters for research and restoration"

The following Supporting Information is available for this article: Methods S1; Notes S1 (with Table S4 and Figs S1–S7); Notes S2; Tables S1–S3.

**Methods S1 Main model formulas used for all Bayesian models of *Stellaria media* traits.**

**Definitions used in all models**

$$y_{i}={trait value}_{i}= response variable$$

$w_{i}=collection week_{i}$ = main explanatory variable

$$f\left( w_{i} \right)=effect of collection week on the trait mean parameter (\mu; k = 10)$$

$$g\left( w_{i} \right)=effect of collection week on the trait variability (\sigma, \varphi, or shape; k = 6).$$

$\alpha$ = intercept,

In the secondary models (Table S2b), a linear covariate term β·xᵢ was added to the mean: the weight of the field-collected maternal seeds (mg) in the G2 seed-weight model, the weight of the sown seeds (mg) in the germination models, and plant biomass (g) in the capsule models.

The function $f\left( w_{i} \right)$describes how the **mean trait response** (μ) changes smoothly across the annual cycle of seed collection, while $g\left( w_{i} \right)$ describes how the **variability of the trait response** (as parameterized by σ, ϕ, or *shape*) changes across the same cycle. Both smooths were implemented using cyclic cubic splines.

**Seed weight (Gaussian distribution)**

$y_{i} = Seed weight$ [mg]

Likelihood: $y_{i}\sim N\left( \mu_{i},\sigma_{i}^{2} \right)$

Mean: $\mu_{i}=\alpha+f\left( w_{i} \right)$

Constant variance would be: $\sigma_{i}=\sigma$

Seasonally varying variance: $ln\left( \sigma_{i} \right)=\alpha_{\sigma}+g\left( w_{i} \right)$

**Germination (beta-binomial distribution)**

$y_{i} = Number of seeds that germinated out of n_{i} \mathrm{sown}$

$$Likelihood: y_{i}\sim BetaBinomial \left( n_{i},p_{i},\phi_{i} \right)$$

$$Mean: logit\left( p_{i} \right)=\alpha+f\left( w_{i} \right)$$

Seasonally varying overdispersion: $\ln\left( \phi_{i} \right)=\alpha_{\phi}+g\left( w_{i} \right)$

**Time to flowering (right-censored; Weibull AFT distribution)**

$y_{i} = Days untill start of flowering$

$$Likelihood: t_{i} | \delta_{i} \sim WeibullAFT(\eta_{i}, k_{i})$$

$$Mean: \eta_{i}=\alpha+f\left( w_{i} \right)$$

Seasonally varying shape: $\ln\left( k_{i} \right)=\alpha_{k}+g\left( w_{i} \right)$

If the event was observed: $\delta_{i}=1$,

If the plant had not yet flowered when monitoring ended (right-censored): $\delta_{i}=0$

**Seed capsules (negative binomial distribution)**

$$y_{i} = Number of seed capsules / reproductive units$$

$$Likelihood:y_{i}\sim NegBinomial\left( \mu_{i},\kappa_{i} \right)$$

$$Mean: ln\left( \mu_{i} \right)=\alpha+f\left( w_{i} \right)$$

Seasonally varying dispersion: $ln\left( \kappa_{i} \right)=\alpha_{\kappa}+g\left( w_{i} \right)$

**Biomass (Gaussian distribution)**

$$y_{i} = total dry biomass [g]$$

Likelihood: $y_{i}\sim N\left( \mu_{i},\sigma_{i}^{2} \right)$

Mean: $\mu_{i}=\alpha+f\left( w_{i} \right)$

Seasonally varying variance: $ln\left( \sigma_{i} \right)=\alpha_{\sigma}+g\left( w_{i} \right)$

Model diagnostics (R-hat, effective sample sizes, divergent transitions, posterior predictive checks) are provided in Notes S1.

**Table S1 Prior distributions used in the Bayesian models of *Stellaria media* traits.** In all models, the explanatory variable, time of seed collection, was represented by a cyclic smooth term. For each trait, we compared models in which only the average response changed with collection week to models in which both the average and the variability (= σ, φ, shape) were allowed to change across the annual cycle. The latter models were always better supported (PSIS-LOO, ΔELPD 13.5–87.3 in G1; Table S2) and are therefore reported.

| **Response** | **Model component** | **Parameter** | **Prior** | **Interpretation** |
| --- | --- | --- | --- | --- |
| **Seed weight** (Gaussian) | Mean | Intercept | Normal(0.4, 0.3) | Mean ≈ 0.4 mg (plausible range ≈ 0.1–0.7 mg) |
|  | Mean | Smooth of collection week | Exponential(1) | Allows mean seed weight to vary smoothly across collection weeks |
|  | Constant Variability† | σ intercept | Normal(−1, 1) | log(σ) prior; median σ ≈ 0.37 mg (central range ≈ 0.14–1.0 mg) |
|  | Variability† | Smooth of collection week | Exponential(1) | Allows variability of seed weight to vary smoothly across collection weeks |
| **Germination rate** (Beta‑binomial) | Mean | Intercept | Student‑t(3, 0, 2.5) | Logit‑scale prior; mean germination ≈ 0.5 (very wide range) |
|  | Mean | Smooth of collection week | Exponential(1) | Allows mean germination probability to vary across collection weeks |
|  | Constant Variability† | φ intercept | Student‑t(3, 0, 2.5) | log(φ) prior; typical variability moderate (wide range) |
|  | Variability† | Smooth of collection week | Exponential(0.5) | Allows germination variability to vary smoothly across collection weeks |
| **Time to flowering** (Weibull) | Mean (AFT) | Intercept | Student‑t(3, 4, 2.5) | log‑time prior; median ≈ 55 days (very wide range) |
|  | Mean (AFT) | Smooth of collection week | Student‑t(3, 0, 2.5) | Allows mean flowering time to vary smoothly across collection weeks |
|  | Constant Variability† | Intercept | Normal(0, 0.7) | log(shape) prior; median ≈ 1 (central range ≈ 0.5–2.0) |
|  | Variability † | Smooth of collection week | Exponential(1) | Allows variability of flowering time to vary smoothly across collection weeks |
| **Seed capsule number** (Neg. binomial) | Mean | Intercept | Normal(4, 1.5) | log‑count prior; mean ≈ 55 capsules (central range ≈ 12–250) |
|  | Mean | Smooth of collection week | Exponential(1) | Allows mean capsule number to vary smoothly across collection weeks |
|  | Constant Variability† | Shape intercept | Normal(0, 0.7) | log(shape) prior; median ≈ 1 (central range ≈ 0.5–2.0) |
|  | Variability† | Smooth of collection week | Exponential(0.5) | Allows variability in capsule number to vary smoothly across collection weeks |
| **Biomass** (Gaussian) | Mean | Intercept | Normal(6, 3) | identity-link prior; mean ≈ 6 g (central range ≈ 3–9 g) |
|  | Mean | Smooth of collection week | Exponential(1) | Allows mean biomass to vary smoothly across collection weeks |
|  | Constant Variability† | σ intercept | Normal(-1, 1) | log(σ) prior; median σ ≈ 0.37 g (central range ≈ 0.14–1.0 g) |
|  | Variability† | Smooth of collection week | Exponential(1) | Allows variability of biomass to vary smoothly across collection weeks |

**Notes on Prior Selection**

- All priors were selected to be weakly informative, avoiding overly restrictive assumptions while preventing extreme posterior estimates.
- Heavy-tailed distributions (e.g., t3) were used where appropriate to improve robustness to outliers and model misspecification.
- For parameters constrained to be positive (e.g. σ, φ, shape), priors were specified on the log scale to ensure positivity and stability in parameter estimation. The reported means and ranges were obtained by exponentiation and represent central prior ranges.
- Prior sensitivity analyses were conducted, and adjustments were made (e.g. tightening the prior on the log(shape) intercept from N(0, 1) to N(0, 0.7) in the Weibull models and from N(1.5, 1) to N(0, 0.7) in the negative binomial models) to eliminate divergent transitions and improve sampling efficiency.

Priors on covariate slopes (Table S2b): Normal(0, 1) for maternal seed weight in the G2 seed-weight model; Normal(0, 5) for seed weight in the germination models (logit scale); Normal(0, 1.5) for biomass and for the truncated-window indicator in the capsule models (log scale); Normal(0, 2) for standardized growth duration in the biomass models (the slope per day in Table S2b was back-transformed). The Bernoulli models of late flowering (> 70 d) used Student-t(3, 0, 2.5) on the intercept and Exponential(1) on the smooth SDs.

**Table S2 Summary of models evaluating effects of seed collection timing on offspring traits of *Stellaria media*.** Seasonal effects were tested by PSIS-LOO comparison of each model with a model without the seasonal smooth of the mean; ΔELPD > 4 and > 2 SE was taken as evidence for an effect. Model formulas are given in Methods S1 and model diagnostics in Notes S1.

**(a) Seasonal effects of seed collection timing (main models, total effects)**

| **Trait** | **Gen** | **Distribution** | ***N*** | **ΔELPD seasonal mean (± SE)** | **Amplitude (95% CrI)** | **Week high → low** | **ΔELPD dispersion (± SE)** |
| --- | --- | --- | --- | --- | --- | --- | --- |
| Seed weight (mg) | G1 | Gaussian | 494 | 143.1 ± 13.3 | 0.212 (0.187–0.237) | 17 → 34 | 13.5 ± 5.7 |
|  | G2 |  | 454 | 19.8 ± 6.0 | 0.070 (0.045–0.107) | 6 → 40 | – |
| Germination rate | G1 | Beta-binomial | 494 | 58.4 ± 9.7 | 0.634 (0.533–0.727) | 40 → 8 | 24.0 ± 6.8 |
|  | G2 |  | 457 | 12.7 ± 5.8 | 0.249 (0.134–0.385) | 40 → 28 | – |
| Time to flowering (d) | G1 | Weibull | 475 | 53.1 ± 9.4 | 31.3 (21.3–47.1) | 8 → 29 | 73.2 ± 10.2 |
|  | G2 |  | 448 | 66.4 ± 11.4 | 50.5 (36.6–74.3) | 6 → 31 | – |
| Biomass (g) | G1 | Gaussian | 475 | 56.9 ± 8.3 | 1.90 (1.33–2.61) | 8 → 31 | 87.3 ± 12.6 |
|  | G2 |  | 425 | 13.6 ± 5.2 | 0.69 (0.43–0.98) | 17 → 32 | – |
| Seed capsules | G1 | Neg. binomial | 467 | 26.6 ± 6.3 | 50.8 (33.1–70.6) | 30 → 8 | 29.5 ± 9.7 |
|  | G2 |  | 425 | 7.4 ± 3.5 | 99.2 (44.9–174.2) | 31 → 8 | – |
| Late flowering (> 70 d) | G1 | Bernoulli | 475 | 55.0 ± 8.6 | 0.69 (0.48–0.87) | 6 → 40 | – |
|  | G2 |  | 448 | 27.2 ± 8.6 | 0.59 (0.35–0.82) | 6 → 34 | – |

**(b) Models including a covariate**

| **Trait** | **Gen** | **Covariate** | ***N*** | **ΔELPD seasonal mean (± SE)** | **Covariate slope (95% CrI)** | **Amplitude ratio†** |
| --- | --- | --- | --- | --- | --- | --- |
| **Covariates (secondary models)** | | | | | | |
| Seed weight (mg) | G2 | Weight of the field-collected maternal seeds (mg) | 454 | 18.3 ± 5.8 | 0.013 (−0.062, 0.089) | 1.01 |
| Germination rate | G1 | Weight of the sown seeds (mg) | 494 | 64.2 ± 10.2 | 2.65 (1.06, 4.23) | 1.08 |
|  | G2 | Weight of the sown seeds (mg) | 454 | 12.3 ± 5.7 | −0.15 (−1.94, 1.61) | 0.99 |
| Seed capsules | G1 | Biomass (g) | 467 | 18.8 ± 5.6 | −0.074 (−0.145, −0.000) | 0.87 |
|  | G2 | Biomass (g) | 424 | 22.0 ± 6.0 | 0.204 (0.157, 0.248) | 1.57 |
| **Sensitivity analyses** | | | | | | |
| Biomass (g) | G1 | Growth duration (d) | 475 | n.c. | 0.070 (0.062, 0.078) | 0.20 |
|  | G2 | Growth duration (d) | 425 | n.c. | 0.056 (0.044, 0.067) | 0.30 |
| Seed capsules | G1 | Capsule window truncated by the end of the experiment (yes/no) | 467 | n.c. | −1.05 (−1.26, −0.83) | 0.73 |

*ΔELPD, difference in expected log predictive density (PSIS-LOO) between the full model and the model without the seasonal mean smooth (seasonal mean) or without the seasonal smooth of the dispersion parameter (σ, φ or Weibull shape; seasonal dispersion, tested in G1 and retained in both generations). Amplitude, difference between the highest and lowest predicted mean across the sampled collection weeks (posterior median, 95% credible interval), in trait units; for germination and late flowering in units of probability. Week high → low, collection weeks with the highest and lowest predicted mean. Covariate slopes are posterior means (95% CrI) on the link scale (identity for seed weight and biomass, logit for germination, log for capsules) per unit of the covariate. † Amplitude of the seasonal curve in the model with the covariate divided by the amplitude in the main model (1 = seasonal effect unchanged). n.c., not computed.* All models converged (R‑hat ≤ 1.01, bulk ESS > 550, tail ESS > 950, no divergent transitions; Notes S1).

*G1, plants raised from field-collected seeds; G2, plants raised from seeds produced by G1 plants. For seed weight, G1 refers to the field-collected seeds and G2 to the seeds produced by G1 plants.*

**Table S3 Correlations of trait values of the same lines between the first (G1) and second generation (G2) of *Stellaria media*, before and after removing the shared seasonal pattern.**

| **Trait** | **Raw r (95% CI)** | **n** | **Within-season r (95% CI)** | **n** |
| --- | --- | --- | --- | --- |
| Seed weight | 0.07 (−0.02 to 0.16) | 454 | – |  |
| Germination rate | 0.20 (0.11 to 0.29) | 457 | – |  |
| Time to flowering | 0.79 (0.75 to 0.82) | 440 | 0.66 (0.61 to 0.71) | 440 |
| Time to seed ripening | 0.70 (0.65 to 0.74) | 432 | – |  |
| Biomass | 0.38 (0.29 to 0.45) | 425 | 0.29 (0.20 to 0.37) | 425 |
| Capsules (G1) / reproductive structures (G2) | 0.21 (0.12 to 0.30) | 425 | 0.13 (0.04 to 0.22) | 425 |

*Raw r, Pearson correlation between the trait values of a line in G1 and G2 (as in Fig. 2). Within-season r, Pearson correlation of the residuals (observed value minus the value predicted by the main model for the collection week), i.e. after removing the shared seasonal pattern; it shows whether lines differ consistently from other lines collected at the same time; computed for the traits with clear cross-generation correlations. Flowering and seed-ripening times of plants that had not flowered or set seed by the end of the experiment were excluded. In G1 only seed capsules were counted, in G2 all reproductive structures. n, number of lines with values in both generations. –, not computed.*

**Notes S1 Model diagnostics.**

All models were fitted with four chains of 2000 iterations each, including 1000 warm-up iterations (CmdStan via brms). No divergent transitions remained in any model after increasing adapt_delta from 0.95 to 0.995 (seed-weight, flowering and capsule models, G2 germination) or 0.999 (biomass models, null models of the seasonal-effect test, G2 flowering model with k = 15). In all main models, late-flowering models and models with covariates, all parameters (including the individual spline coefficients) had R-hat ≤ 1.01, bulk effective sample size (ESS) > 550 and tail ESS > 950. Among the auxiliary models, three had an R-hat of 1.012 (the two null models for time to flowering and the G1 biomass model with growth duration as linear covariate) and one comparison model had a bulk ESS of 392 (seed weight G1 with constant dispersion); these values are close to the usual thresholds and do not affect the conclusions (Table S4). Posterior predictive checks, overall and grouped by collection season, reproduced the observed distributions well for all traits except time to flowering in G2: here the observed distribution was strongly right-skewed, with a narrow main peak at 45–47 d and a minority of late- or non-flowering plants. Because flowering was recorded every 2–3 d, the narrow main peak partly reflects the monitoring interval. The late plants (flowering after > 70 d or not at all: 11% in G1, 6% in G2) came almost exclusively from seeds collected in winter and spring, where they formed a second group (G1: 26% of winter- and of spring-collected plants; G2: 21% and 10%), and were nearly absent among plants from summer- and autumn-collected seeds (≤ 3%; Fig. S1). We therefore analysed late flowering separately (Table S2a).

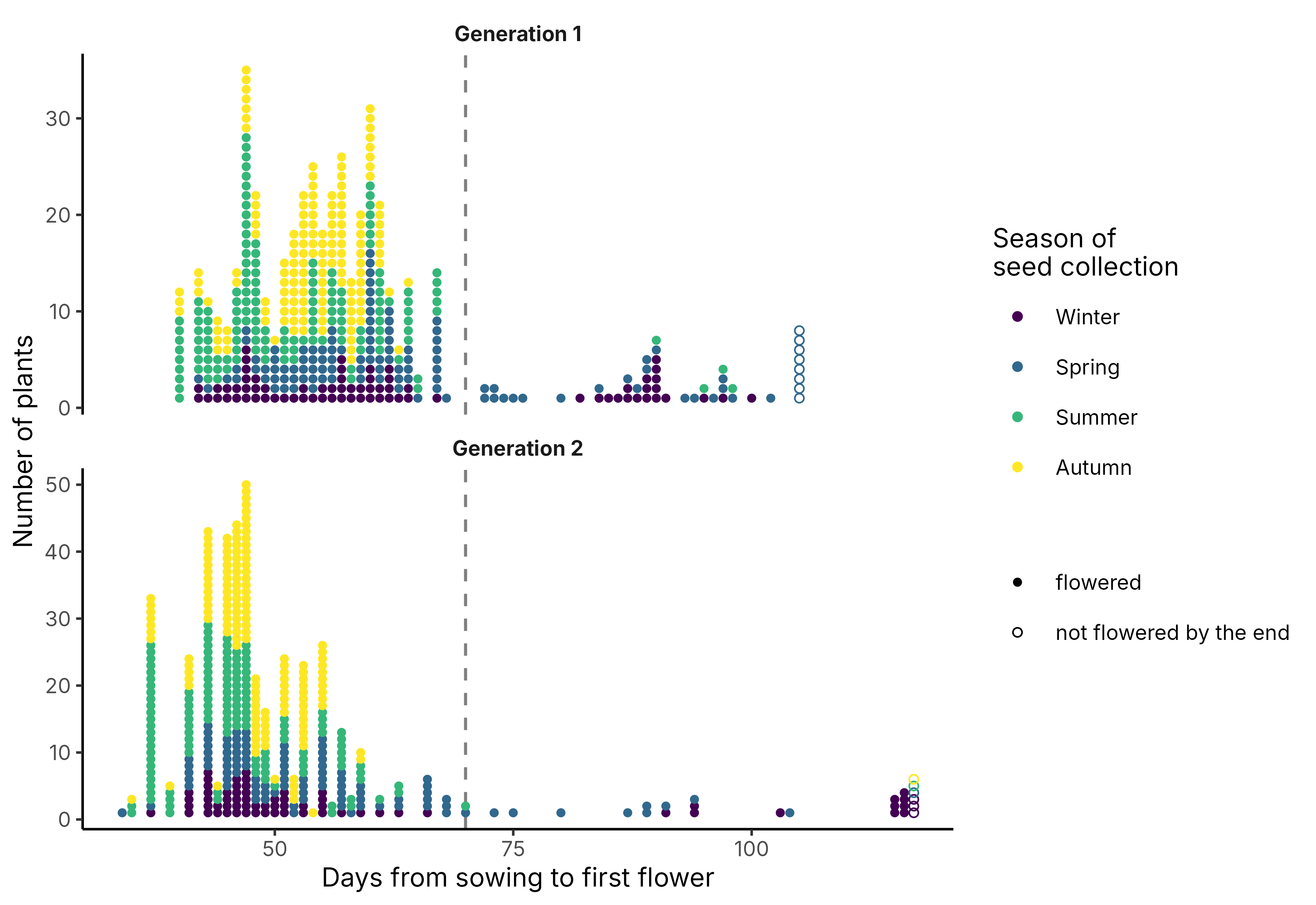

**Fig. S1** Flowering times of all plants in generation 1 and generation 2 of *Stellaria media*. Each dot is one plant, stacked by day of first flower and coloured by season of seed collection; open dots: plants that had not flowered by the end of the experiment (day 105 in generation 1, day 117 in generation 2), shown at that day. Seedlings that wilted before day 70 are not shown. Dashed line: day 70, the cut-off used for late flowering.

**Table S4** Convergence diagnostics of all fitted models. N, number of observations; R-hat, agreement between chains (values ≤ 1.01 indicate convergence); ESS bulk / ESS tail, effective sample size for estimates such as means / for the limits of 95% intervals (values > 400 are considered sufficient); Div., number of divergent transitions (should be 0). R-hat and ESS are the worst values across all model parameters. Null models are the models without the seasonal smooth used for the seasonal-effect test.

**Main models**

| Model | N | R-hat | ESS bulk | ESS tail | Div. |
| --- | --- | --- | --- | --- | --- |
| Seed weight, G1 | 494 | 1.003 | 703 | 1184 | 0 |
| Seed weight, G2 | 454 | 1.008 | 649 | 1258 | 0 |
| Germination, G1 | 494 | 1.005 | 845 | 1237 | 0 |
| Germination, G2 | 457 | 1.005 | 650 | 956 | 0 |
| Time to flowering, G1 | 475 | 1.003 | 957 | 1520 | 0 |
| Time to flowering, G2 | 448 | 1.003 | 949 | 1411 | 0 |
| Biomass, G1 | 475 | 1.005 | 1010 | 1466 | 0 |
| Biomass, G2 | 425 | 1.006 | 830 | 1259 | 0 |
| Seed capsules, G1 | 467 | 1.003 | 645 | 1343 | 0 |
| Seed capsules, G2 | 425 | 1.003 | 553 | 1034 | 0 |

**Late flowering**

| Model | N | R-hat | ESS bulk | ESS tail | Div. |
| --- | --- | --- | --- | --- | --- |
| Late flowering, G1 | 475 | 1.003 | 1205 | 1803 | 0 |
| Late flowering, G2 | 446 | 1.002 | 817 | 1801 | 0 |

**Models with covariates**

| Model | N | R-hat | ESS bulk | ESS tail | Div. |
| --- | --- | --- | --- | --- | --- |
| Seed weight, G2 + maternal seed weight | 454 | 1.005 | 764 | 1130 | 0 |
| Germination, G1 + seed weight | 494 | 1.007 | 747 | 1054 | 0 |
| Germination, G2 + seed weight | 454 | 1.004 | 712 | 1143 | 0 |
| Seed capsules, G1 + biomass | 467 | 1.006 | 653 | 1404 | 0 |
| Seed capsules, G2 + biomass | 424 | 1.003 | 651 | 1111 | 0 |

**Sensitivity analyses (Notes S2)**

| Model | N | R-hat | ESS bulk | ESS tail | Div. |
| --- | --- | --- | --- | --- | --- |
| Biomass, G1 + growth duration (linear) | 475 | 1.012 | 622 | 1235 | 0 |
| Biomass, G2 + growth duration (linear) | 425 | 1.003 | 954 | 1566 | 0 |
| Biomass, G1 + growth duration (smooth) | 475 | 1.004 | 971 | 1799 | 0 |
| Biomass, G2 + growth duration (smooth) | 425 | 1.005 | 1198 | 1106 | 0 |
| Seed capsules, G1 + truncation indicator | 467 | 1.004 | 807 | 1360 | 0 |
| Seed capsules, G1 + biomass, without truncated plants | 442 | 1.005 | 901 | 1433 | 0 |

**Model comparison (constant dispersion, k = 15, log-normal)**

| Model | N | R-hat | ESS bulk | ESS tail | Div. |
| --- | --- | --- | --- | --- | --- |
| Seed weight, G1, constant dispersion | 494 | 1.006 | 392 | 848 | 0 |
| Germination, G1, constant dispersion | 494 | 1.003 | 802 | 1440 | 0 |
| Time to flowering, G1, constant dispersion | 475 | 1.003 | 638 | 986 | 0 |
| Biomass, G1, constant dispersion | 475 | 1.006 | 676 | 1094 | 0 |
| Seed capsules, G1, constant dispersion | 467 | 1.004 | 612 | 1154 | 0 |
| Time to flowering, G1, k = 15 | 475 | 1.007 | 837 | 1386 | 0 |
| Time to flowering, G2, k = 15 | 448 | 1.003 | 579 | 1260 | 0 |
| Time to flowering, G1, log-normal | 475 | 1.008 | 744 | 1143 | 0 |
| Time to flowering, G1 + seed weight | 475 | 1.002 | 794 | 1356 | 0 |

**Null models (seasonal-effect test)**

| Model | N | R-hat | ESS bulk | ESS tail | Div. |
| --- | --- | --- | --- | --- | --- |
| Biomass, G1 | 475 | 1.006 | 801 | 1445 | 0 |
| Biomass, G2 | 425 | 1.005 | 874 | 1196 | 0 |
| Seed capsules, G1 | 467 | 1.007 | 574 | 971 | 0 |
| Seed capsules, G1 + biomass | 467 | 1.003 | 831 | 1190 | 0 |
| Seed capsules, G2 | 425 | 1.002 | 848 | 1524 | 0 |
| Seed capsules, G2 + biomass | 424 | 1.002 | 925 | 1507 | 0 |
| Time to flowering, G1 | 475 | 1.012 | 581 | 934 | 0 |
| Time to flowering, G2 | 448 | 1.012 | 681 | 1050 | 0 |
| Germination, G1 | 494 | 1.003 | 705 | 1487 | 0 |
| Germination, G1 + seed weight | 494 | 1.004 | 662 | 1210 | 0 |
| Germination, G2 | 457 | 1.009 | 812 | 991 | 0 |
| Germination, G2 + seed weight | 454 | 1.003 | 745 | 1389 | 0 |
| Late flowering, G1 | 475 | 1.005 | 862 | 852 | 0 |
| Late flowering, G2 | 446 | 1.006 | 1029 | 978 | 0 |
| Seed weight, G1 | 494 | 1.006 | 802 | 1335 | 0 |
| Seed weight, G2 | 454 | 1.004 | 671 | 1152 | 0 |
| Seed weight, G2 + seed weight | 454 | 1.008 | 601 | 1207 | 0 |

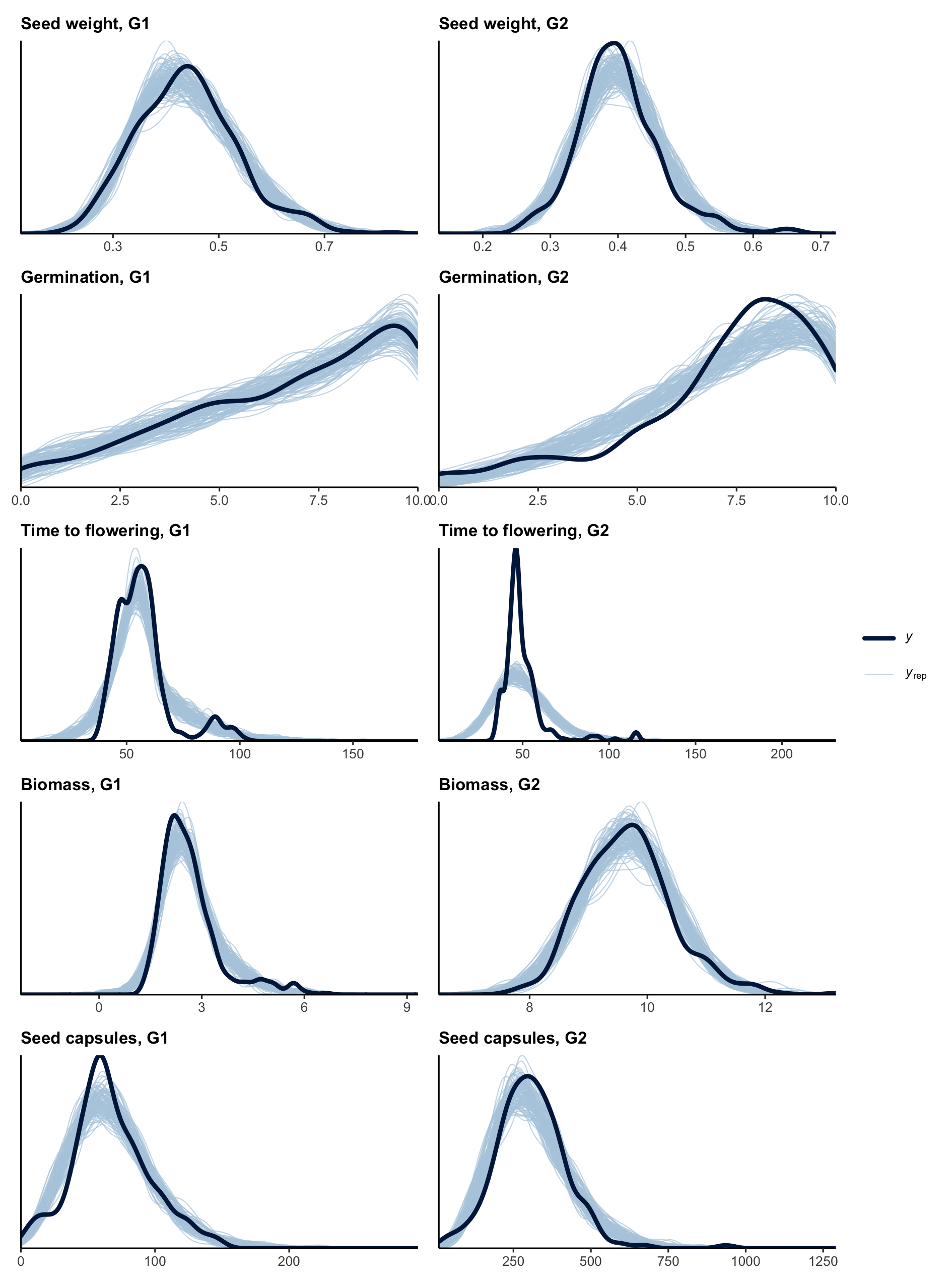

**Fig. S2** Posterior predictive checks of the main models: distribution of the observed data (dark line) and of 100 data sets simulated from the fitted model (light lines). Censored flowering times are shown at their censoring day.

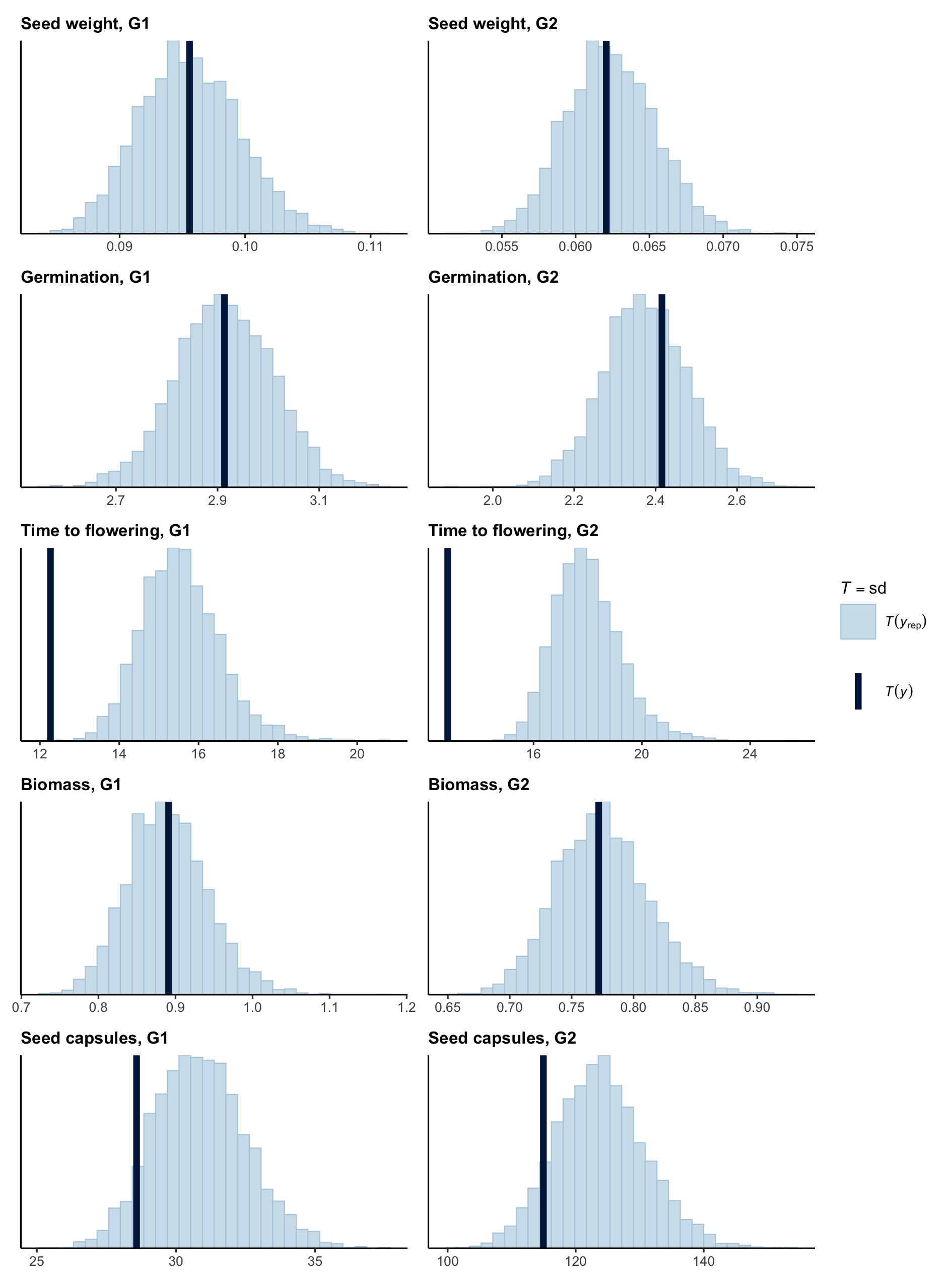

**Fig. S3** Posterior predictive checks of variability: standard deviation of the observed data (dark line) and of 4000 simulated data sets (histogram). For time to flowering, censored values are treated as observed, so the observed standard deviation is underestimated.

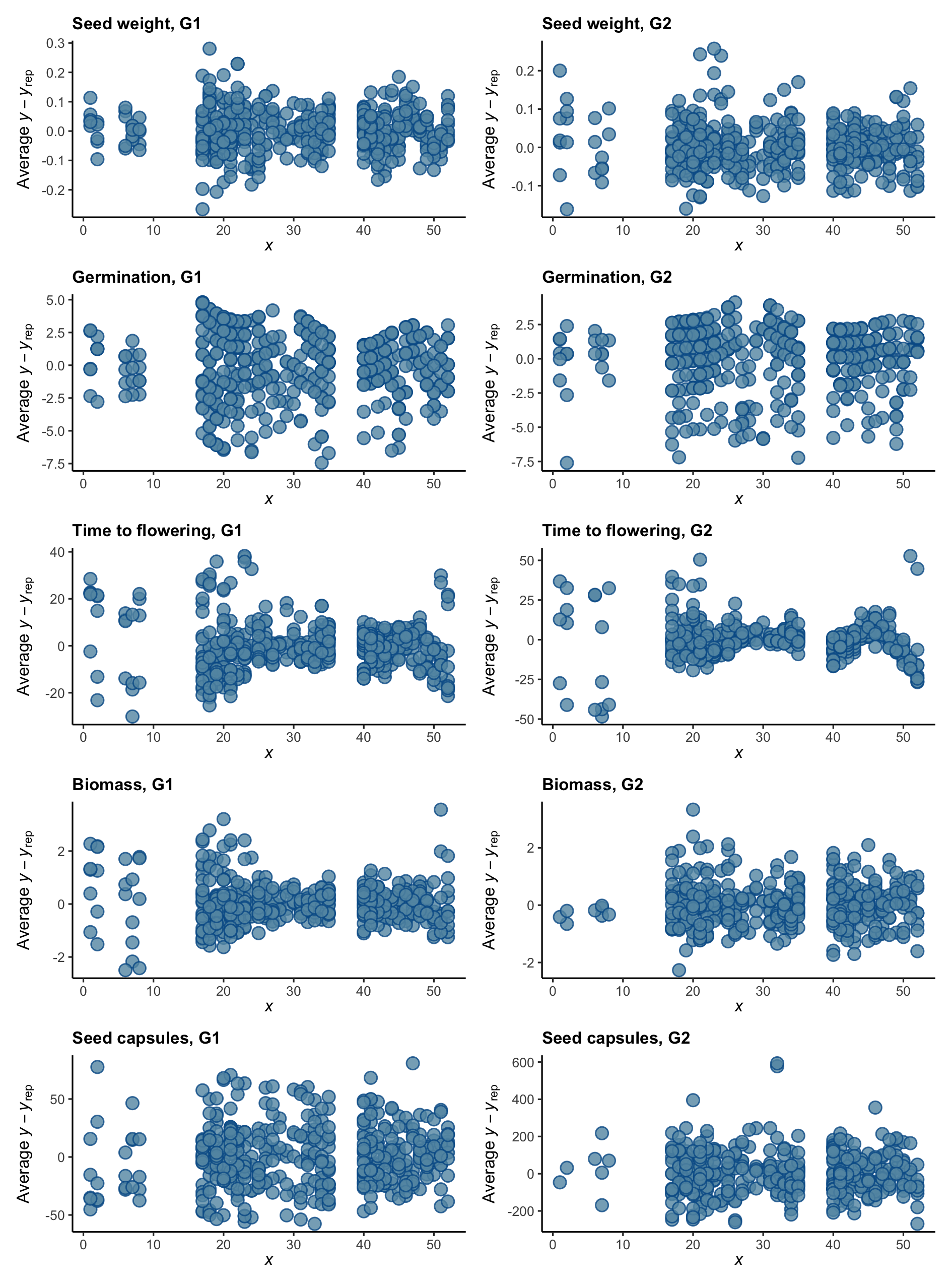

**Fig. S4** Average prediction error (observed minus predicted) against collection week for the main models. Points scattered around zero without a seasonal pattern indicate that the cyclic smooth captures the seasonal pattern.

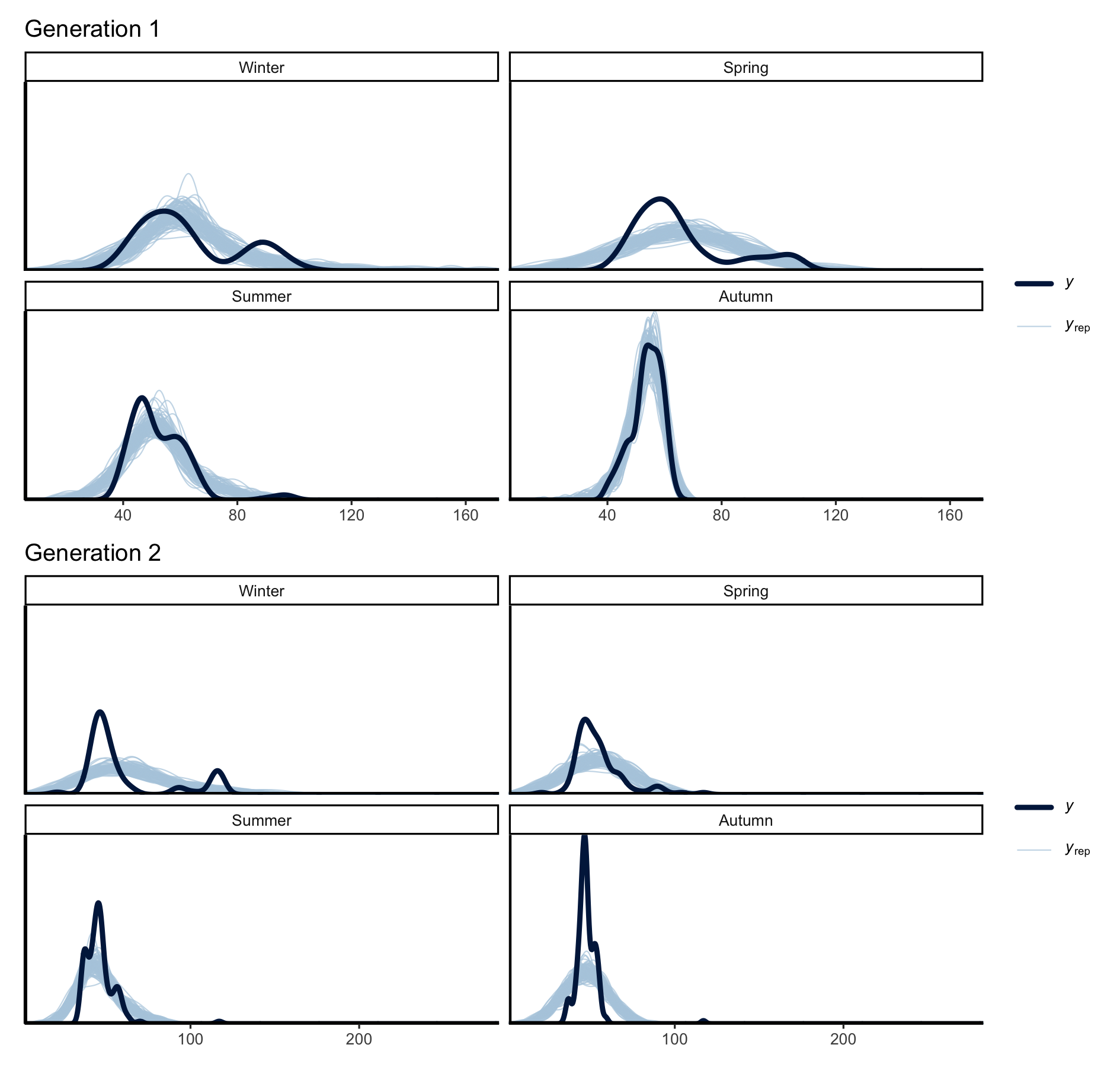

**Fig. S5** Posterior predictive checks of time to flowering, separately for the four seasons of seed collection. Most plants flowered after c. 40–65 days; a minority of late- or non-flowering plants came almost exclusively from seeds collected in winter and spring. The Weibull model describes one group of flowering times and therefore spreads this second group out; we analysed late flowering separately (Fig. S6).

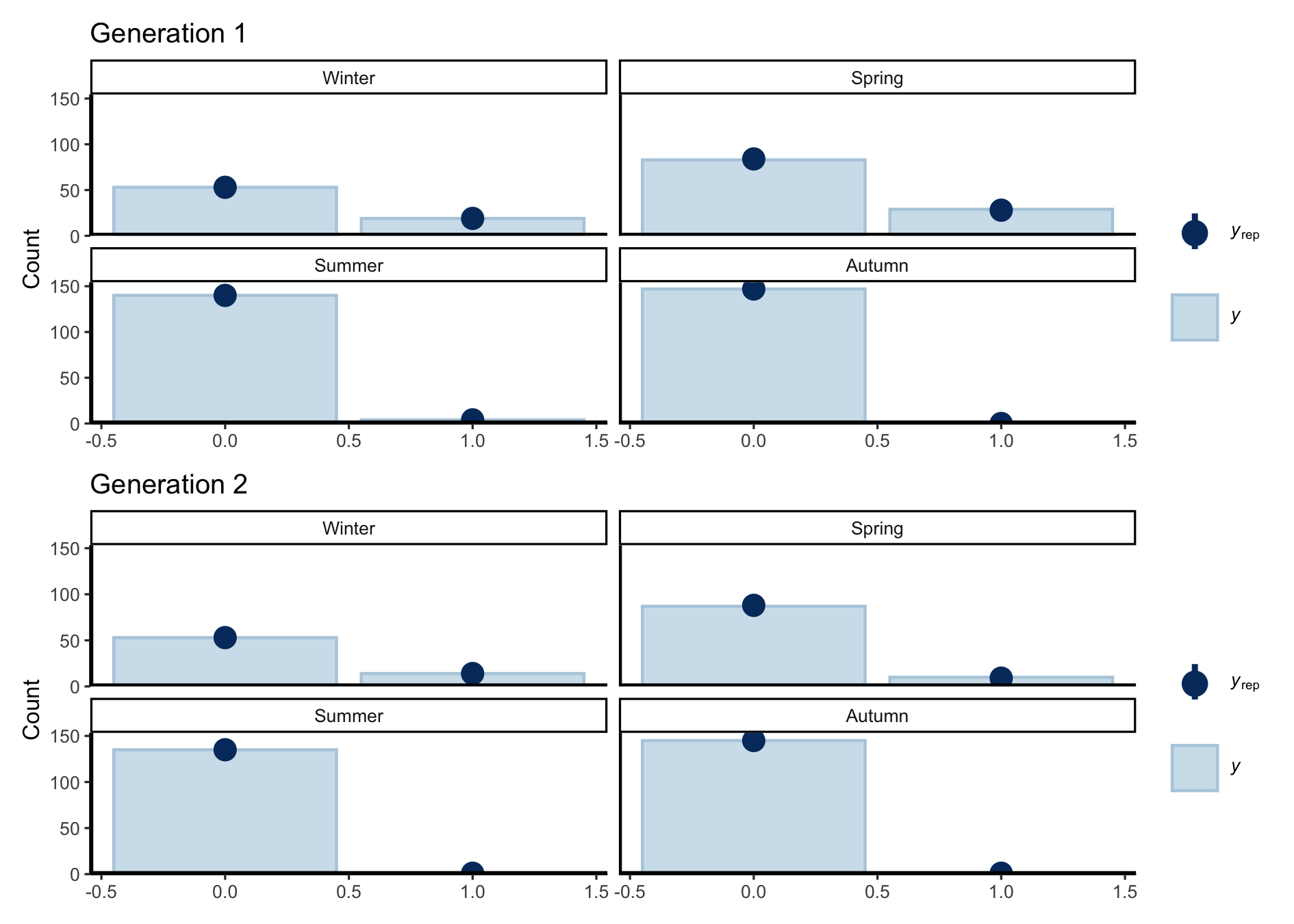

**Fig. S6** Posterior predictive checks of the late-flowering models (flowering after > 70 days or not at all): observed numbers of early (0) and late (1) plants (bars) and 95% intervals of simulated numbers (points and lines), per season of seed collection.

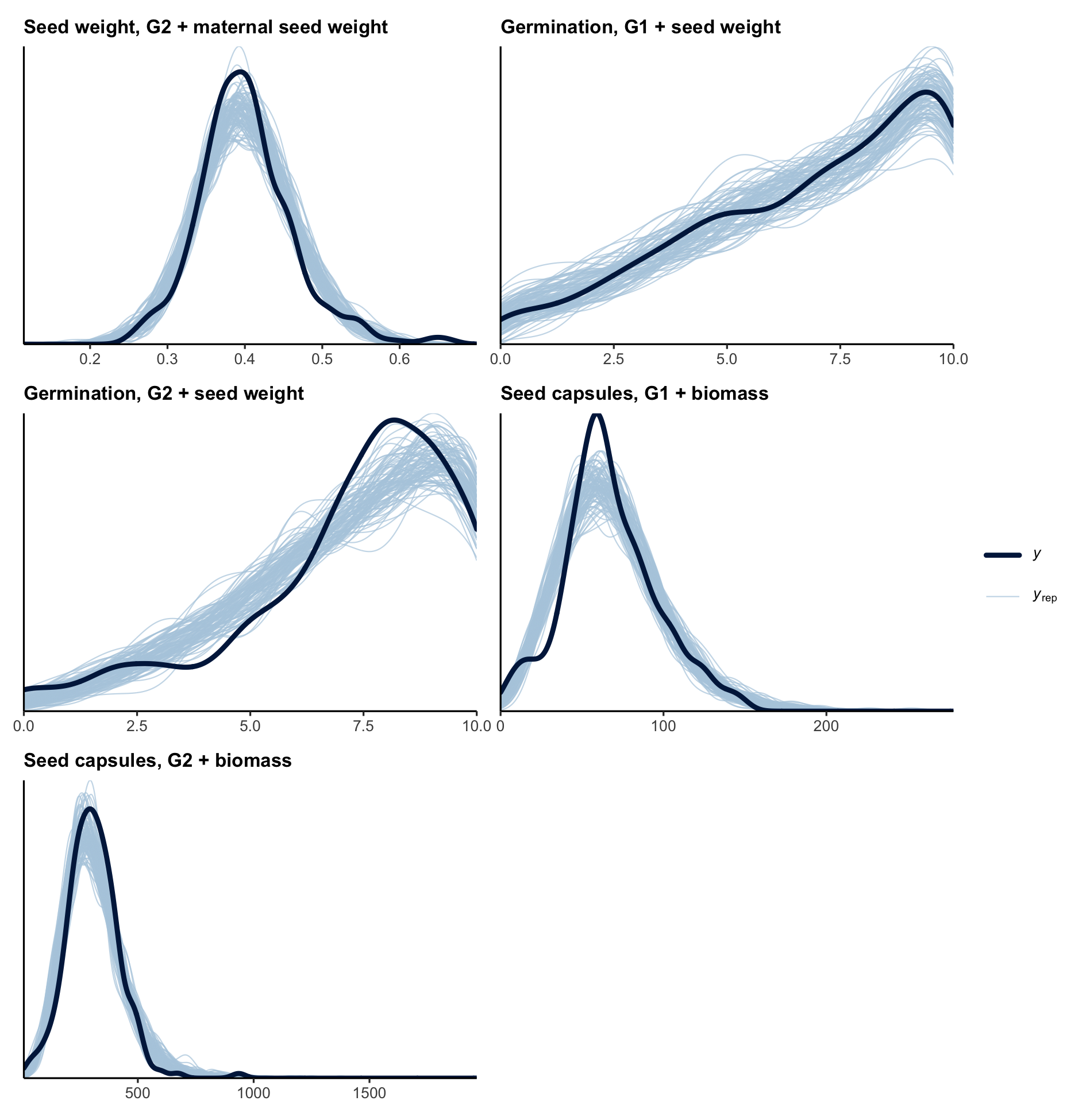

**Fig. S7** Posterior predictive checks of the models with covariates (seed weight or biomass), as in Fig. S2.

**Notes S2 Sensitivity analyses.**

*Model structure.*

Increasing the basis dimension of the seasonal smooth for time to flowering from k = 10 to k = 15 did not clearly improve predictive performance (ΔELPD = 2.2 ± 1.8 in G1 and 6.4 ± 3.8 in G2, both < 2 SE) and changed the predicted curves only in periods without seed collection; we therefore used k = 10 for all traits. A log-normal instead of a Weibull distribution for time to flowering was not better supported (ΔELPD = −11.4 ± 12.8).

*Growth duration and biomass.*

Plants were harvested two weeks after their first ripe capsule (at the latest at the end of the experiment), so later-flowering plants grew for longer before harvest. Within collection weeks, plants that grew for longer had more biomass than the seasonal mean (correlation between growth duration and the deviation from the seasonal mean: r = 0.62 in G1 and 0.37 in G2); in G1 this was mainly due to the plants that were still growing at the end of the experiment (day 105). We therefore refitted the biomass models with the number of days from sowing to harvest (standardized within each generation) as an additional covariate, first as a linear term (prior Normal(0, 2)) and, because biomass did not increase strictly linearly with growth duration, also as a smooth term (k = 4). In the linear models, biomass increased by 0.070 g (95% CrI 0.062–0.078) in G1 and 0.056 g (0.044–0.067) in G2 per additional day of growth. At average growth duration, the seasonal amplitude of biomass decreased from 1.90 g (95% CrI 1.33–2.61) to 0.38 g (0.08–0.79; linear) or 0.38 g (0.18–0.69; smooth) in G1, and from 0.69 g (0.43–0.98) to 0.21 g (0.01–0.53) or 0.16 g (0.01–0.44) in G2, i.e. by 70–80% in both generations.

*Truncated capsule collection (G1).*

For 25 G1 plants, the first ripe capsule appeared less than 14 days before the end of the experiment, so their capsules were collected over a shorter period. In a capsule model with an indicator for these plants, they had c. 65% fewer capsules (coefficient −1.05 on the log scale, 95% CrI −1.26 to −0.83). Accounting for them reduced the seasonal amplitude in capsule number from 50.8 (95% CrI 33.1–70.6) to 36.9 capsules (23.5–54.2) without changing the seasonal pattern (maximum in week 30, minimum in week 8). The slightly negative relationship between capsule number and biomass in G1 (slope −0.074, 95% CrI −0.145 to −0.000) disappeared without these plants (0.037, −0.034 to 0.111). G2 was not affected, because all reproductive structures (including buds and flowers) were counted, and plants that had not finished by the end of regular monitoring were moved to the net house and have no capsule data.
